# Foldnano: an extensible open web platform for DNA nanostructure design

**DOI:** 10.64898/2026.12.18.775071

**Authors:** Tom Claes, Jorn Vekemans, Luka Van Gyes, Xin Shi

## Abstract

Computer-aided design has played a central role in advancing DNA nanotechnology. Many design methods are distributed as standalone applications, requiring developers to build user interfaces and connect to other tools while making it harder for designers to combine methods in a single workflow. Here, we introduce Foldnano, an open, extensible web platform for designing DNA nanostructures. Foldnano supports lattice-based and wireframe designs in a browser-based editor with coordinated 2D and 3D views. Designers can import and export existing caDNAno designs, export models for downstream simulations, and visualize simulation trajectories alongside the original design. A Python plugin system lets developers bring new methods and existing tools into the same workspace. Developers can reuse the platform’s interface and focus on implementing their methods, while designers can use newly released plugins alongside built-in tools for editing, visualization, and simulation analysis. Foldnano is freely available at foldnano.xinshilab.com, and the source code is available at https://github.com/XinShiLab/foldnano under the MIT license.

**GRAPHICAL ABSTRACT:** 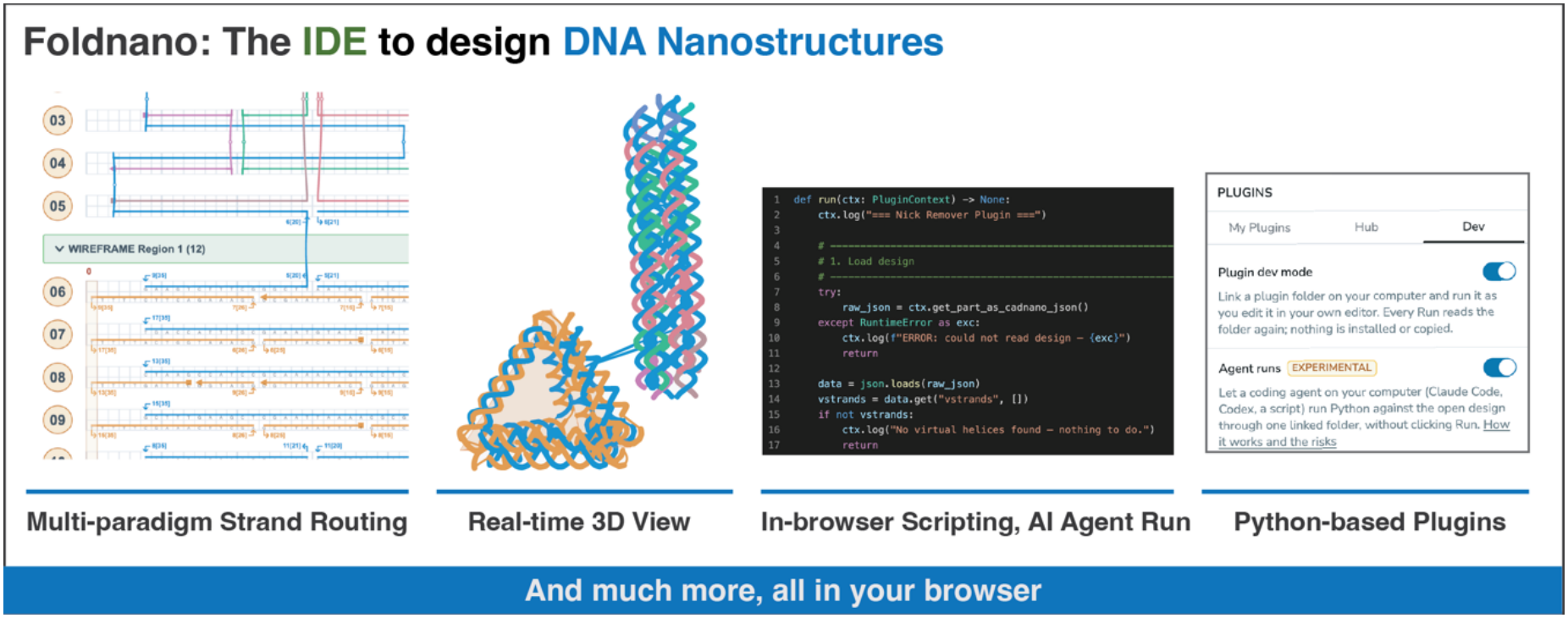

## INTRODUCTION

Over the last three decades, DNA nanotechnology has matured into an array of nanoscale engineering techniques that are revolutionising the frontiers of many research fields including sensing, drug delivery, immunology, and data storage (1). The growth in complexity and expressiveness of DNA nanotechnology is in large part driven by generations of computationally assisted tools for structural design, modification, and simulation. Examples include caDNAno for lattice-based scaffolded origami (2), scadnano for browser-based and scriptable design (3), and methods for wireframe, scaffold-free and curved geometries (4-8). Complementary tools support structural visualisation, mechanical analysis and molecular simulation, including CanDo (9), oxView (10), oxDNA (11), mrDNA (12), and SNUPI (13).

Several environments already integrate different design approaches or stages of the design process. Adenita combines multiple folding strategies and supports the assembly of components into larger structures (9), while ENSnano provides a general-purpose three-dimensional design interface (14). MagicDNA integrates geometric design with simulation-based evaluation (15), and ATHENA (16) and DNAforge (17) bring multiple wireframe design methods into shared interfaces. These developments illustrate the value of connecting complementary methods within a common workflow.

Nevertheless, for method developers, making a new routing, analysis or sequence-design method accessible to non-specialists often requires substantial supporting infrastructure: file import, editing views, three-dimensional inspection, result review and export. At the same time, structure designers face the reciprocal challenge of moving structures between programs to combine editing, analysis, visualisation and simulation preparation. Building on existing integration efforts, we therefore sought to provide a shared, extensible design environment in which independently developed methods could reuse common infrastructure and operate alongside built-in tools.

Here we present Foldnano (https://foldnano.xinshilab.com), an open-source, browser-based platform for DNA nanostructure design (Fig. 1, Supplementary Note 1). Foldnano requires no installation and provides a familiar strand-routing interface for users of caDNAno-style designs. Existing caDNAno files can be imported as an entry point into the platform, preserving the topology and visual organisation needed for continued editing. Compatibility with this established workflow provides a low barrier to entry for existing design workflows to be ported to Foldnano, but Foldnano’s capability extends beyond that (Supplementary Note 2). Foldnano’s internal model is organised around design regions, allowing different lattices and wireframe, and off-lattice freeform regions to coexist within one structure. Each imported caDNAno design is treated as a separate design region, allowing designers to integrate them into larger, more complex designs without lattice constraints, especially with the recent developments in large scaffolds (18, 19).

**Figure 1:**
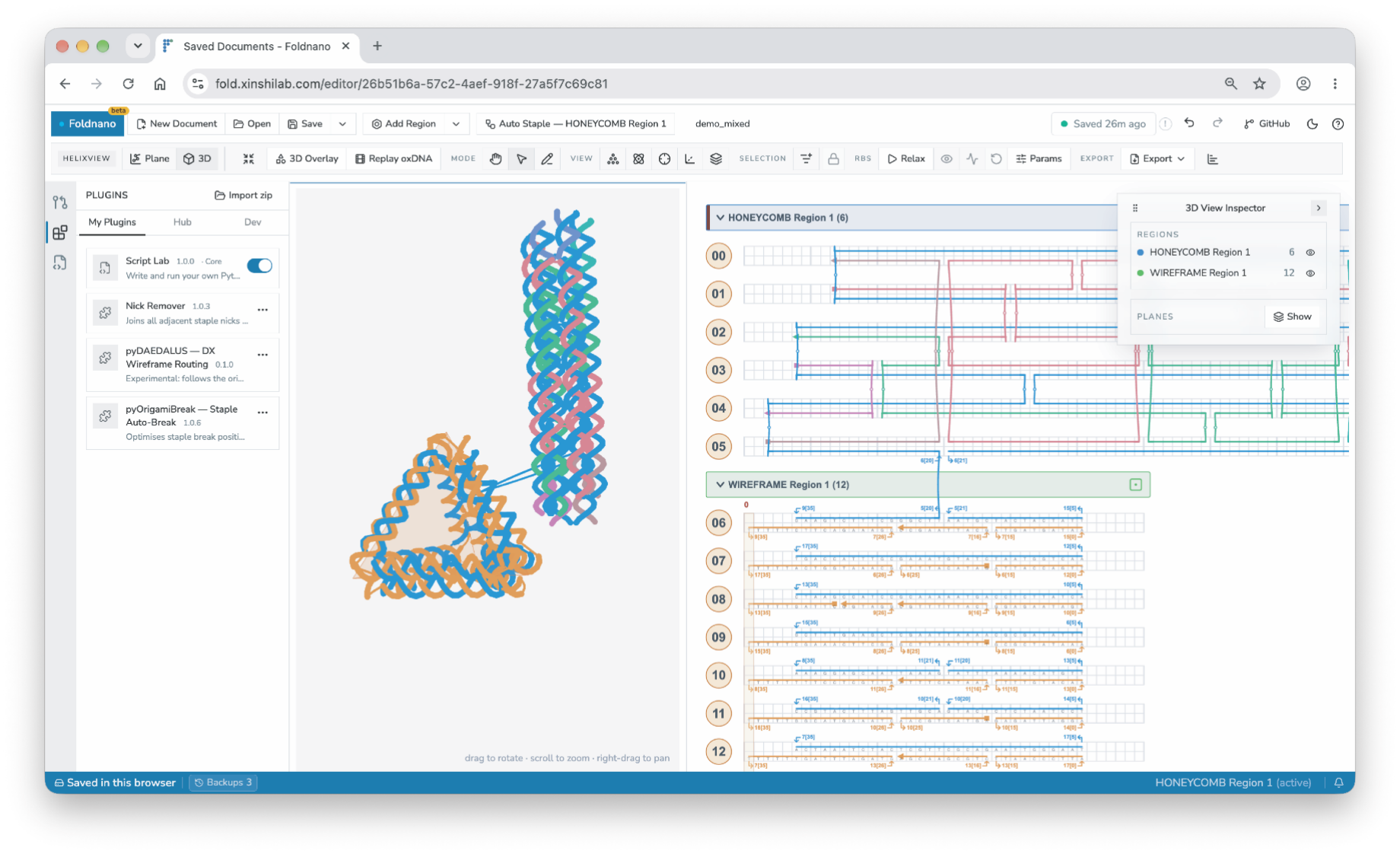
Foldnano’s user interface. A two-region DNA origami design comprising a short six-helix bundle connected to a wireframe tetrahedron. The 3D preview appears on the left and the 2D strand-routing view on the right. Unconstrained crossovers are represented by paired connection markers in place of connecting lines for reduced visual clutter. The plugin panel at the far left shows several installed plugins. The design shown here is purely illustrative, not a tested design. Foldnano runs in a web browser without requiring registration or installation. Pressing ‘?’ key displays contextual help for the visible interface controls.

Foldnano combines this design environment with an in-browser Python plugin runtime. Method developers can reuse the editor’s design model, visualisation and application workflow, while designers can use plugins alongside built-in tools. Simulation export and linked inspection of oxDNA trajectories connect downstream evaluation to the original strand routing, supporting iterative design and revision.

Foldnano is implemented in TypeScript and Svelte and runs as a static client-side web application. The working copy of each design is stored locally in the browser, and design data is not uploaded unless the user explicitly initiates an external operation (such as syncing to GitHub). For projects that benefit from shared history, Foldnano includes GitHub-based version control, including commits, branches, diffs and a visual commit graph. These features bring routine software-engineering practices into DNA nanostructure design while keeping data local and editing experience smooth and lightweight.

### Design workflow

#### A region-based workflow for integrated DNA nanostructure design

To combine lattice-based and wireframe geometries, as well as scaffolded and scaffold-free structures, within a single design, we introduced a region-based design workflow. A structure is organised into design regions, each associated with a reference plane in three-dimensional space. Following caDNAno’s convention, virtual helices (VHs) provide positions along which DNA strands can be routed. Each VH has a coordinate frame defining its position, axis direction and rotation about that axis relative to the region’s reference plane. In lattice regions, VHs occupy lattice positions with parallel axes perpendicular to the plane. In freeform and wireframe regions, individual VHs can have independent positions and orientations. Translating or rotating a reference plane moves all VHs in its associated region together. DNA strands belong to the structure rather than to individual regions and can therefore be routed across region boundaries. This allows regions with different geometries and design paradigms to share scaffold or staple strands.

When creating a region, users choose an initial reference plane aligned with the XY, YZ or XZ plane, which can subsequently be translated and rotated. The editing workflow then depends on the region type. For lattice regions, the workflow closely follows caDNAno: users add or remove VHs on a lattice grid in the helix view and edit strand routing in the strand view. For wireframe structures, users import an ASCII PLY reference mesh and run a routing plugin (e.g. community plugin pyDAEDALUS-foldnano, converted from the original pyDAEDALUS codebase from Bathe BioNanoLab (6), redistributed under GPLv2 or later licence) to generate helices and strands. For freeform structures, users can draw VHs in the helix view, initially placing them either within or perpendicular to the reference plane. Once VHs are present, strands can be drawn and connected within and between regions. Compatible lattice regions can be exported individually as caDNAno JSON files, although connections to other regions are not preserved. The complete multi-region design is preserved in the native Foldnano JSON format (‘`.fn.json`’), which is also readable in a text editor.

The strand-view editor provides tools for introducing insertions and deletions, colouring oligos and assigning sequences. Users can also annotate free 5’ and 3’ ends with predefined or custom modifications, which are included in oligo CSV exports. In lattice regions, potential crossover sites consistent with the lattice geometry are marked to guide routing. Highlighting options help users inspect circular strands and oligos shorter or longer than a number of nucleotides that user chooses. Display controls reduce visual clutter; for example, hiding unconstrained crossovers replaces their connecting lines with paired directional markers labelled with the corresponding helix and base positions. Detailed instructions are available in the online user guide.

### Interactive 3D visualisation of strand routing

Alongside the strand-routing view, Foldnano provides an interactive 3D view of the current structure (Supplementary Note 3). In the line representation, each oligo follows the geometry defined by the virtual-helix frames and retains its colour from the strand-routing view. This simplified representation reduces visual clutter and emphasises strand paths and connections within the overall structure. It supports inspection during design rather than providing an atomistic representation; an optional nucleotide-level view shows the DNA backbones and base pairing in greater detail.

The two views share a common selection: segments or oligos selected in the strand-routing view remain fully coloured in 3D, while unselected strands become semi-transparent. Routing changes are reflected automatically in the 3D view, allowing users to inspect their spatial consequences while editing. Users can also restrict the display to selected strand segments, reducing clutter when examining a particular part of the design.

Protein structures imported as PDB files can be overlaid with the DNA design at the same physical scale. Proteins are displayed as Cα backbone traces and can be translated and rotated independently in the 3D view. These overlays allow users to inspect relative dimensions and spatial arrangements when designing DNA–protein hybrid structures.

### Simulation export and trajectory-guided design inspection

Multi-region designs can be exported directly for downstream simulation with oxDNA or mrDNA. Before export, users can apply the built-in rigid-body relaxation to reduce excessive distances between connected regions of the structure. Inspired by oxView’s rigid-body relaxation (10), Foldnano uses an independent implementation that constructs rigid blocks directly from the design topology rather than spatial clustering. Continuous strand segments and overlapping complementary strands are grouped together, and constrained lattice crossovers join these groups into larger rigid blocks. Unconstrained crossovers act as springs between blocks, allowing them to translate and rotate while preserving their internal geometry. Relaxation operates across design regions and provides an initial configuration for subsequent molecular simulation. The resulting layout can be exported as configuration (‘`.dat`’) and topology (‘`.top`’) files for oxDNA, or as a nucleotide-coordinate and connectivity (‘`.txt`’) file for mrDNA.

Following an oxDNA simulation, users can load the trajectory and its topology file back into Foldnano for replay alongside the corresponding design (Fig. 2A). For simulations generated from Foldnano’s own export, simulated nucleotides are mapped back to their original strand identities and design positions, preserving the oligo colours used in the editor. Clicking a strand in the replay selects the corresponding oligo and brings its routing into view in the strand editor. Conversely, selecting segments in the strand editor highlights their counterparts in the trajectory. This connection helps users trace structural features observed during simulation back to the routing that produced them, guiding subsequent design revisions.

**Figure 2:**
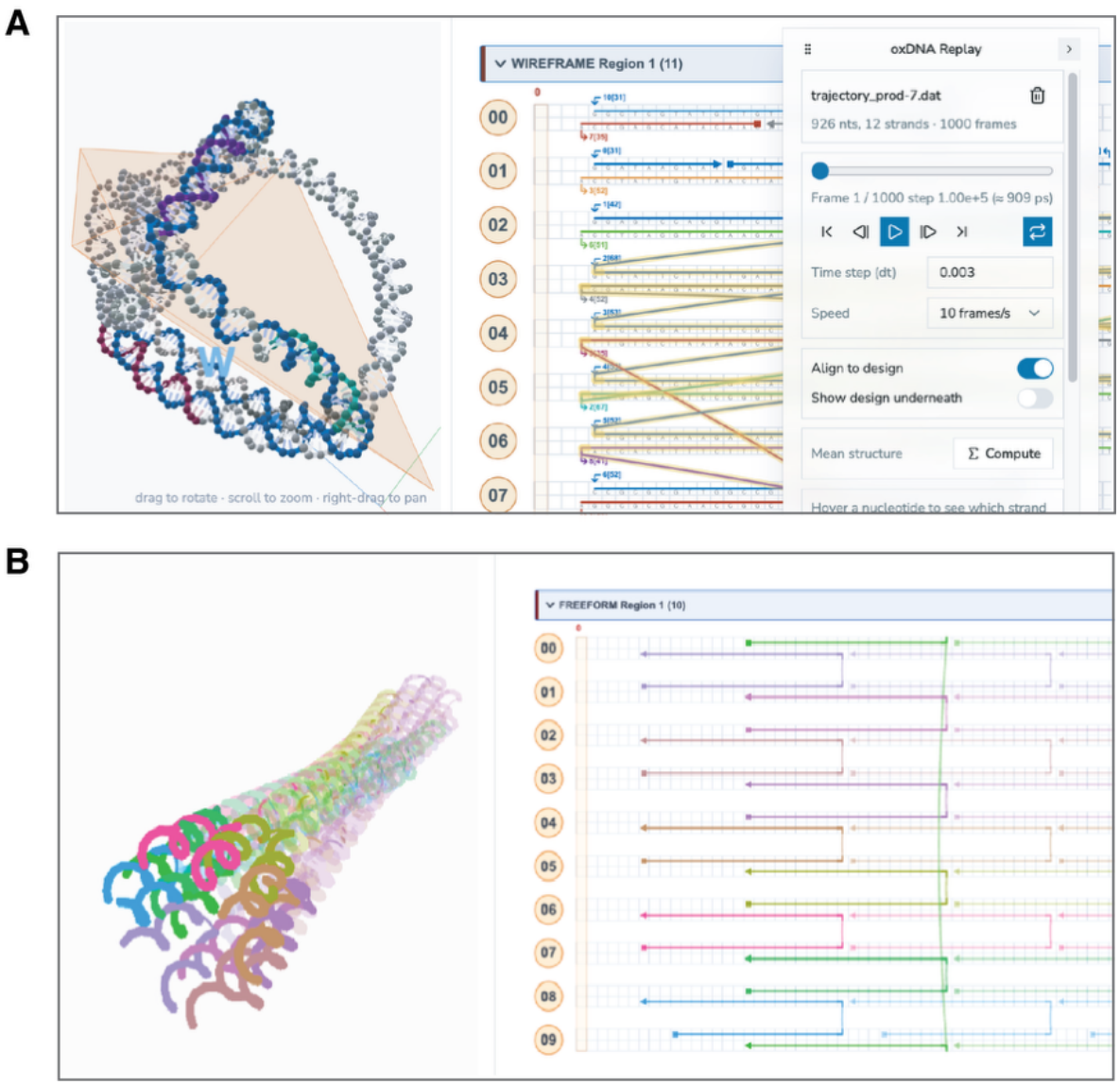
Other notifiable features. (**A**) An example of oxDNA simulation playback with an interactive mapping to the strand routing design; (**B**) An example structure (a 10-helix tube) built by mirrored oligos, after rigid-body relaxation.

### Repeat units and linked mirror oligos

Foldnano supports repeat units for designs that reuse a local motif across a larger structure. A user can duplicate a selected set of strands or segments to create repeated copies while preserving the relationships needed for later inspection and editing. This is useful for lattice-like or modular DNA nanostructures, where a design often grows by repeating a small routing pattern rather than drawing every strand independently.

A related feature, linked mirror oligos, helps maintain symmetry after duplication (Fig. 2B). Linked mirror oligos are particularly useful for symmetric or periodic assemblies, where paired strands should remain coordinated during design refinement. When a linked oligo is edited, the corresponding mirrored oligo can be updated consistently, providing a first step toward more general tile-based structure design in Foldnano. Figure 2B illustrates this workflow with a tile-based nanotube generated using linked mirror.

### An in-browser Python plugin runtime

To allow method developers to reuse the design environment, Foldnano includes a Python runtime based on Pyodide, which runs CPython compiled to WebAssembly within the browser. A coordination layer connects Python plugins to the TypeScript application, while APIs provide access to design data and editing operations. We chose Python to facilitate reuse of existing tools in DNA nanotechnology communities and to support developers familiar with scientific computing in Python.

Users can install plugins from the Plugin Hub or import a local ZIP bundle containing the plugin’s code, manifest and supporting files (Fig. 3A). During installation, Foldnano stores the bundle and registers the plugin locally in the browser’s IndexedDB database. Activating a plugin prepares its Python environment and installs its declared dependencies. When the user clicks Run, the bundle is extracted into the runtime’s virtual file system, and the application supplies the design data and user parameters to the ‘`run(ctx)`’ function in ‘`plugin.py`’. A run can produce console output, structured results, downloadable artefacts and proposed design changes. Users can inspect the output before applying changes, which are recorded as a single undoable operation.

**Figure 3:**
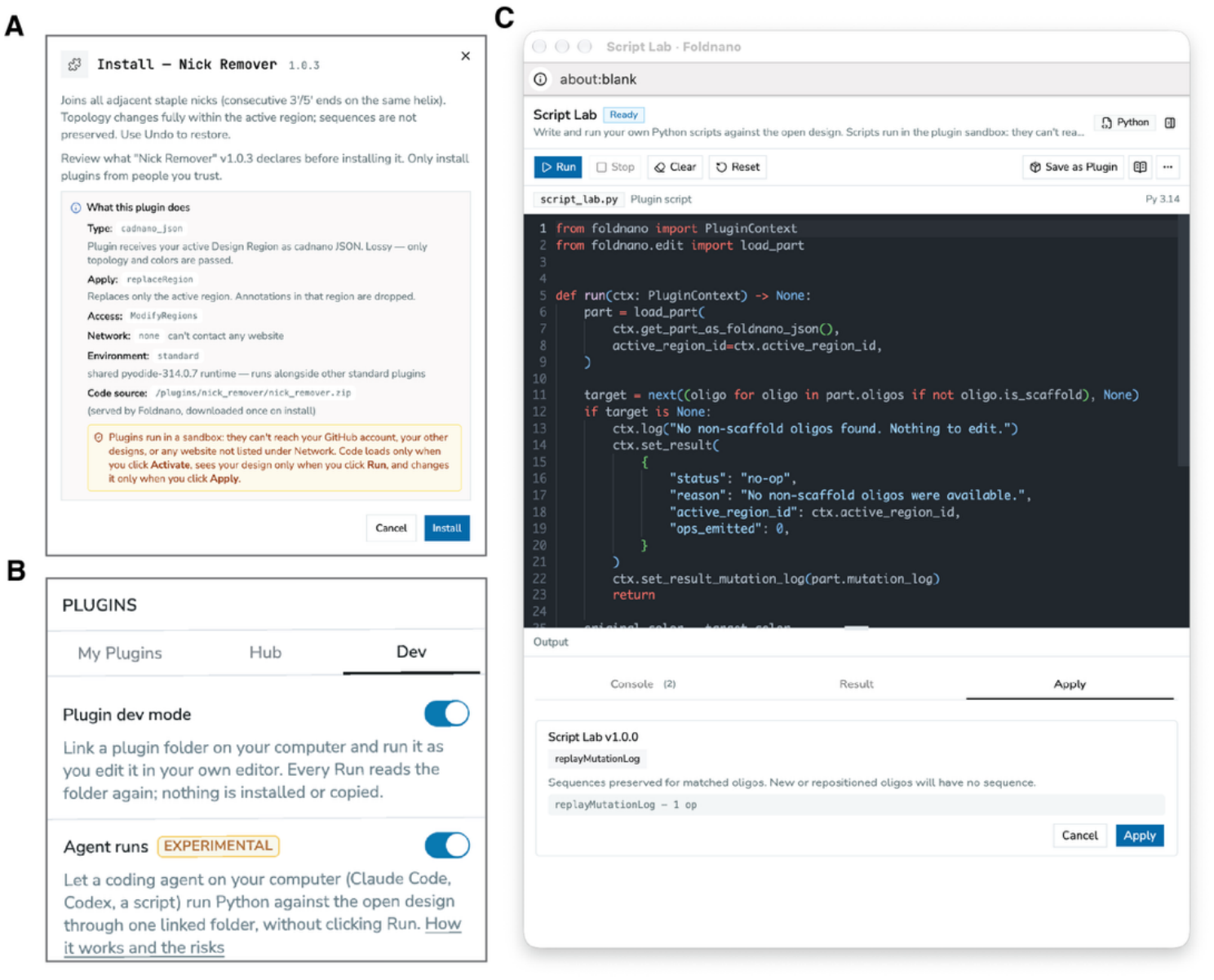
Python plugin runtime. (**A**). Built-in Script Lab for editing designs programmatically with Python script. (**B**) Example of a plugin installation dialog which shows the essential information about a plugin based on its manifest. (**C**) Plugin development mode and AI Agent run toggles.

Foldnano supports three formats for exchanging design data with plugins. The first, ‘`cadnano_json’`, supplies the active lattice region in the classic caDNAno JSON format. Plugins can process this input and return a revised caDNAno JSON object for application to the region. This format facilitates integration of existing tools that already operate on caDNAno files. However, it cannot represent connections between regions or annotations such as sequences and oligo modifications. Depending on the application strategy, Foldnano can restore cross-region connections and preserve existing annotations where the returned structure permits matching.

The second format, ‘`foldnano_json`’, supplies a snapshot of the current part, including all its regions, strand topology, sequences and annotations. Its structure matches the corresponding part entry in a native Foldnano JSON file. Developers can inspect the design using parsing helpers or work directly with Python dictionaries, modify the data and return a revised JSON representation. This approach provides access to the full part data without restricting edits to the operations exposed by the editing API. Before offering the result for application, Foldnano validates its structure and reconstructs the proposed replacement on a separate copy to check its integrity. The validated result then replaces the current part according to the declared application strategy.

The third format, ‘`foldnano_edit`’, is the recommended approach for plugins that edit designs through supported operations. It provides a mutable Python representation of the current part. Developers change supported properties or call editing methods, which update this Python model and record the operations in a mutation log. After execution, the main application replays the log against the design through its model-editing operations. This separates plugin execution from changes to the live design while providing validation, optional region scoping and undoable application.

Each plugin’s manifest, ‘`fplugin.json`’, declares its data format, application strategy, dependencies and requested network access, which users can review before installation. Plugins execute in an isolated browser environment without direct access to the user’s local file system or Foldnano’s browser storage. Network requests are restricted to the infrastructure required to load the runtime and dependencies, together with hosts declared by the plugin.

Existing Python tools can be adapted by separating their computational routines from any original user interface, adding a manifest and providing a ‘`plugin.py`’ entry point that exchanges inputs and outputs with Foldnano. The required changes depend on the tool’s dependencies and their compatibility with the browser runtime. In Supplementary Note 4, we demonstrate this process using pyOrigamiBreak (20) from Shawn M. Douglas’s laboratory.

### AI-assisted design through the plugin API

Foldnano’s human-readable JSON format allows large-language-model (LLM)-based coding agents to modify design files directly. However, these files contain interdependent references between helices, oligos, segments and connections, making direct editing susceptible to inconsistencies. Even structurally valid changes may target unintended strands or introduce sequence mismatches that are difficult to recognise when many edits are made together.

To support a more controlled workflow, we implemented an agent-run interface built on the plugin development mode (Fig. 3B). In this mode, users link a local plugin folder, and Foldnano reads its updated files for each run. Agent runs extend this arrangement with a file-based communication channel: a coding agent writes Python scripts and execution requests into the linked folder, Foldnano executes them against the open design through the plugin runtime, and results are written back for the agent to read. Setup generates an ‘`AGENTS.md`’ instruction file, a ‘`CLAUDE.md`’ companion, Python API stubs and a command-line helper. After each run, the agent receives execution output, application status and a structural overview of the design, allowing subsequent actions to build on the result.

This interface can be used by coding agents capable of writing files and executing local commands, including agents powered by locally hosted models. Communication between Foldnano and the agent requires no server connection; whether design information is sent to an external model provider depends on user’s own agent’s configuration. With the recommended ‘`foldnano_edit`’ format, supported edits are recorded as mutation logs and applied through Foldnano’s model operations. This reduces the risk of broken internal references, although it does not guarantee that the resulting design is scientifically appropriate or matches the user’s intent. Therefore, further inspection and simulation is still needed. Users and the coding agent can also request a dry run or require approval before application.

The Python scripts provide a readable record of the requested operations, complemented by run records containing code hashes, parameters, outputs and application outcomes. Retaining these scripts, for example under version control, supports inspection and reuse. Because agent scripts use the same entry-point convention and APIs as plugins, reusable procedures can be packaged as plugins for later use.

### In-browser scripting with Script Lab

Alongside plugin development mode and AI agent runs, Foldnano provides Script Lab, a built-in plugin for users who wish to write Python directly within the design environment (Fig. 3C). Script Lab includes an in-browser code editor in which scripts run using the ‘`foldnano_edit`’ interface. Proposed changes pass through the same editing checks and application workflow as other plugins. Once applied, they appear in the coordinated 2D and 3D views and can be undone or redone as a single operation. Users can save scripts as reusable plugins, reopen them for editing and save updated versions. These plugins can be exported as ZIP bundles for sharing with colleagues or public distribution.

### Community plugins

Community plugins can be developed and maintained independently of Foldnano, with their own source code, repositories and licences. The Plugin Hub provides a shared discovery and installation point: community plugin bundles are hosted through a GitHub-based registry (https://github.com/XinShiLab/foldnano-plugins) and downloaded when users choose to install them. This separates the development of individual methods from the design environment while making them accessible within a common workspace. Further details of the plugin architecture are provided in Supplementary Note 4, and an up-to-date development guide is available at https://foldnano.xinshilab.com/docs/plugin-development/plugin-quickstart

### Higher-order assembly of parts

Many DNA nanostructures are constructed through higher-order assembly of separately folded components. Such assemblies can combine repeated copies of the same component, distinct components, or a mix of both. To support their design, Foldnano documents can contain multiple parts and multiple instances of each part. Each instance can be translated and rotated in the 3D workspace independently, allowing users to inspect the proposed assembly and guide the design of inter-part interfaces. Instances share their underlying part definition, so edits to a component are reflected in every copy. All visible instances can be exported together for downstream simulation with oxDNA or mrDNA.

Foldnano also automatically detect potential sticky ends, both within a single part and between parts, based on the sequences of unpaired single-stranded DNA spans, and automatically list them (Figure 4). User can choose to confirm these binding sites so Foldnano can continuously monitor their sequences and warn users if there is any mismatch happens.

**Figure 4:**
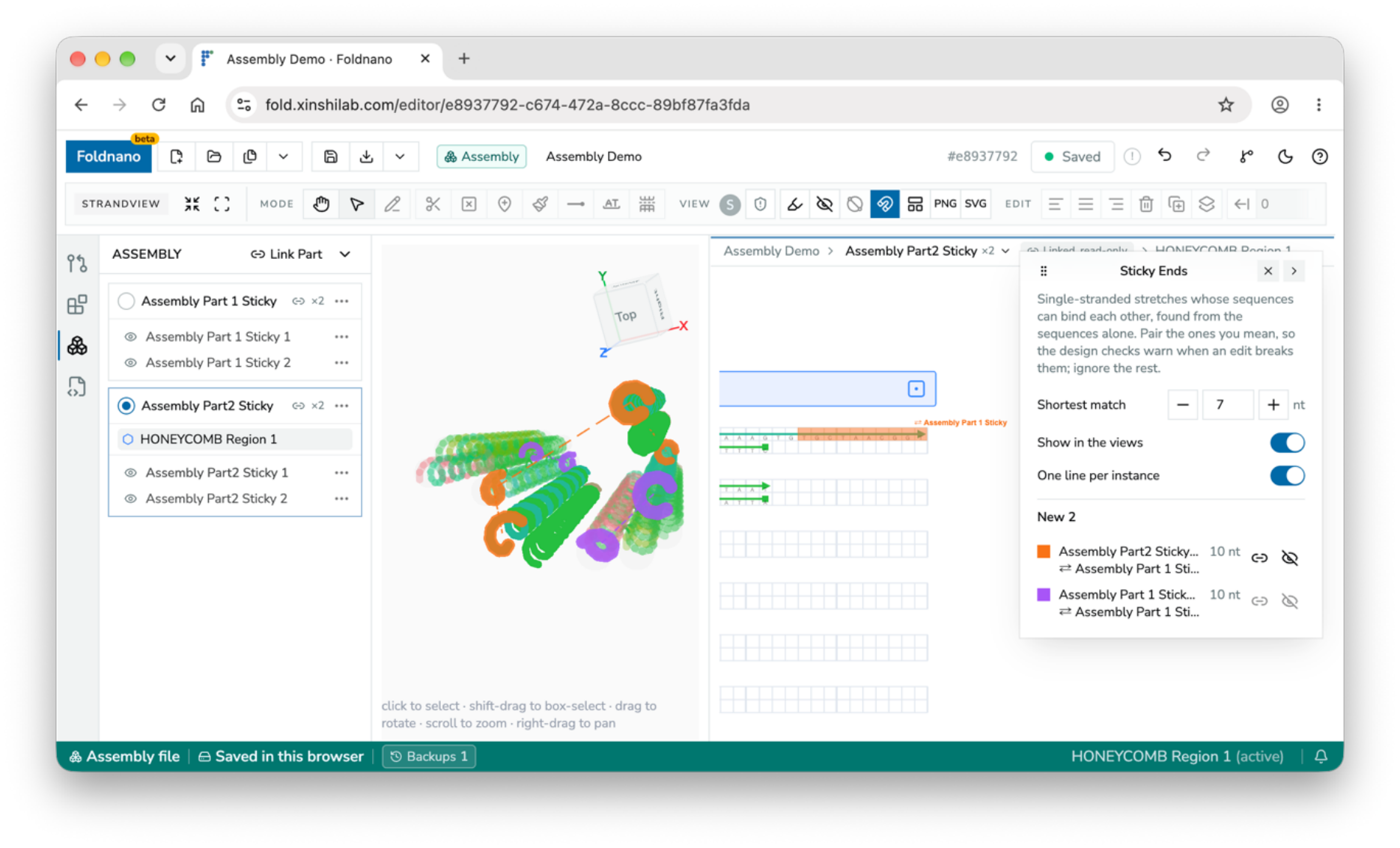
High-order assembly. The user interface of an assembly file contains two separately designed “Parts”, each with two instances. The sticky ends from each part are automatically detected based on the sequences of unpaired ssDNA spans.

A part represents a component intended to be folded separately before assembly. This differs from a design region, which defines the placement and editing rules for helices within a part. Each part can contain multiple regions of different lattice or wireframe types, and strands, including scaffolds, can connect these regions within the component. The choice between organising a structure as regions within one part or as separate parts therefore depends on the intended routing, folding and assembly strategy.

### Additional design and management tools

Foldnano also support a GitHub-based version control with branches, design comparisons and a visual commit history; scaffold maps showing staple connections along the scaffold; and oligo reports for reviewing sequences, lengths and terminal modifications. Further details are provided in Supplementary Note 5 and the online user manual.

### Limitations

Foldnano integrates design workflows within deliberate boundaries. Exchange with caDNAno supports interoperability with established lattice designs but cannot preserve all information represented in Foldnano’s native document format. Similarly, the interactive 3D design preview and rigid-body relaxation support structural inspection and simulation preparation; they do not replace molecular-dynamics simulations. Foldnano is therefore intended as an extensible design platform that connects specialised methods, rather than a replacement for every dedicated tool. Its goal is to make these methods easier to combine, share and use.

## Conclusion

In summary, Foldnano is an extensible, integrated environment for DNA nanostructure design, serving two complementary communities: researchers who design nanostructures and researchers who develop design methods and algorithms. By providing shared infrastructure for editing, visualisation and interoperability, it allows method developers to focus on their algorithms while making those methods accessible within a common design workflow.

Foldnano combines browser-based editing, modelling across design paradigms, interactive three-dimensional visualisation, Python extensibility, simulation export and versioned design management in a single open-source platform. Its region-based model and plugin interfaces provide a common foundation for methods with different geometric and computational requirements. We hope this foundation will support a growing ecosystem of interoperable DNA nanostructure tools.

Future development will strengthen connections with downstream modelling tools. Foldnano already supports simulation export and linked inspection of oxDNA trajectories; closer integration of simulation setup and execution could further streamline the cycle between design, evaluation and revision. We also anticipate extending the plugin interfaces in response to community needs, supporting additional routing strategies, sequence-design routines, analysis tools and design paradigms within the shared environment.

Foldnano is freely available at https://foldnano.xinshilab.com, and the source code for the tested release is available under the MIT licence at https://github.com/XinShiLab/foldnano.

## Supporting information

Supplementary Notes 1- 5, Figures S1- S6, Tables S1- S2, Codebox S1, and References

## ACKNOWLEDGEMENTS

We thank Prof. Aleksei Aksimentiev and Dr. Christopher Maffeo for their help with mrDNA export. AI coding agents including various models from Claude and Codex were used throughout the development of the application for code generation and review.

## AUTHOR CONTRIBUTIONS

X.S. conceived the project, developed the application, and drafted the manuscript. L.V.G. co-developed the application’s plugin system, tested the import-export workflow, and contributed to the documentation. T.C. and J.V. validated the application through practical design workflows, generating test structures and performing simulations using exported files.

## SUPPLEMENTARY DATA

Supplementary Notes 1-5, Figures S1-S6, Tables S1-S2, Codebox S1, and References

## DATA AVAILABILITY

Foldnano is available at https://foldnano.xinshilab.com. User and plugin-development documentation are available at https://foldnano.xinshilab.com/docs. Source code for the tested release is available at https://github.com/XinShiLab/foldnano under the MIT license. Test designs, exported files, validation scripts, environment specifications and raw logs are available at the code base. Documentation available on the application’s website is released under Creative-Common CC-BY 4.0 license. Code samples in documentation are under MIT license.

