## Supplementary Notes 1- 5, Figures S1- S6, Tables S1- S2, Codebox S1, and References for "Foldnano: an extensible open web platform for DNA nanostructure design"

*Corresponding author. Email: xin.shi@kuleuven.be


**This file includes:**


Supplementary Note 1. Software architecture

Supplementary Note 2. Cadnano compatibility and sequence validation

Supplementary Note 3. 3D structure rendering and export

Supplementary Note 4. Plugin-system architecture and development

Supplementary Note 5. Other noticeable features shipped at first release

Supplementary Figures S1-S7

Supplementary Tables S1-S2

Supplementary Codebox S1

Supplementary References 1-13

### Supplementary Note 1. Software architecture

The full up-to-date user manual and documentation for developing the main software and plugins are included at foldnano.xinshilab.com/docs.

Foldnano is implemented as a client-side single-page application built on SvelteKit 2 with Svelte 5, using TypeScript throughout. With the exception of a thin server-side OAuth/API proxy for GitHub integration, the entire design tool (domain model, geometry, rendering, undo history, and local persistence) executes in the browser. This local-first design means a user's working design lives in the browser's IndexedDB store and is only synchronised to a remote Git repository when explicitly requested; no design data passes through, or is required to pass through, an application server.

#### Layered design

The codebase separates concerns into four layers with a strict, one-directional data flow:

```
Routes/UI Components → Canvas Editor (modes & tools) → Commands → DNA Model
```

User interface (UI) components read reactive state directly off model objects (via Svelte 5's `$state/$derived` primitives) but never mutate them. Editor "tools", one per interaction mode (select, draw, break, insert, skip, paint, modify, etc.), translate pointer and keyboard events into calls to a command layer. Every command mutates the model inside a transaction (`historyStack.tx(...)` for small, patch-recordable edits, or `historyStack.snapshotTx(...)` for structural edits where a whole-document snapshot is the safer unit of undo). Mutation outside a transaction is technically possible but is treated as a bug: it will not be undoable and is disallowed by convention. This gives the application a single, auditable funnel through which all design edits pass, which in turn is what makes a uniform undo/redo stack, autosave, and GitHub diffing possible without ad hoc bookkeeping in each tool.

#### Domain model

The persistent domain model has no dependency on any rendering or view technology. The model classes use Svelte 5 runes (`$state`, `$derived`) directly on their fields as a change-notification mechanism, which provides reactivity to the model. Its root, `FoldnanoDocument`, holds one or more `Parts`. A Part is the sole owner and mutator of DNA topology: it holds every `VirtualHelix`, every `Oligo`, a global segment lookup table, and a spatial index, and it is the only object in the system permitted to write to that state (individual model classes such as `VirtualHelix` or `StrandSet` expose no public mutators of their own). Placement and coordinate-system concerns are factored out of `Part` into two auxiliary object types: a Plane is a persisted 3D coordinate frame (origin plus two in-plane axes and a normal), and a `DesignRegion` is a named, typed grouping of virtual helices bound to a plane that determines how that subset is laid out and edited (`honeycomb` lattice, `square` lattice, or unconstrained "`freeform`" 3D placement). This plane/region decomposition allows a single `Part` to mix, for example, a lattice-based scaffold region with a freeform region built from external structural coordinates, with lab-frame placement for any virtual helix always obtained through one indirection point, `part.getVirtualHelixFrame(vh)`, that dispatches to the owning region's geometry logic. That single entry point is consumed uniformly by the 3D viewer, the rigid-body relaxation step, and the oxDNA exporter, so those three otherwise-independent consumers cannot disagree about where a helix sits in space. A simplified listing of these interfaces is given in Code Box S1.

Below `Part`, a `VirtualHelix` owns two `StrandSets` (one per direction), each of which stores only the identifiers of the `OligoSegments` occupying it rather than direct references, with resolution going through a part-global `segmentId → OligoSegment` map. `Oligos` are themselves part-global rather than region-owned, since **a single routed strand can legally cross between regions** (a plane boundary is a placement concept, not a topology boundary). Each `OligoSegment` carries a five-prime end, a three-prime end, and an ordered array of base "slots" holding sequence text and skip/insertion state; crossovers are represented uniformly as a directional connection from a three-prime end to a five-prime end. Positional identity in this model is deliberately decoupled from display order: a virtual helix's stable identity is a UUID (`vh.id`), while its on-screen row index (`vh.listRow`) is a derived, rebuildable projection assigned by `Part.syncListRows()` whenever region order changes. A parallel spatial index keyed on that same stable identity (rather than on display row) provides `O(1)` hit-testing for the 2D strand view without needing invalidation on reorder or region-collapse, a property that matters because the strand viewer re-queries this index on every pointer move.

#### Reactivity and rendering

State reactivity is implemented with Svelte 5 runes rather than a separate state-management library: model classes that need to trigger UI updates are written with `$state`-annotated fields and compiled from `.svelte.ts` source files (plain `.ts` is reserved for non-reactive logic), and reactive collections use `SvelteSet`/`SvelteMap` wrappers so that inserts and deletes into sets of segments or virtual helices propagate to dependent views. Three independent rendering surfaces consume the same underlying model without duplicating it: a 2D "strand view" built on the Konva.js canvas library renders the linear base-pair diagram and handles most direct editing interaction; an SVG-based "helix view" renders the lattice or freeform plane layout used for placing and reordering virtual helices; and a `Three.js`-based 3D view renders the folded structure in lab-frame coordinates, including an optional transient rigid-body relaxation pass whose output is explicitly render-only and never written back into the persisted model.

#### History, persistence, and synchronisation

Undo/redo is implemented as an explicit `HistoryStack` of recorded patches (or, for structural edits, full document snapshots) produced by the command layer described above; this same transaction boundary is reused to drive autosave thresholds. Persistence follows a local-first pattern: the live in-memory document is written to IndexedDB (via the Dexie.js wrapper) as the working copy. Version control integration with GitHub is layered on top of, rather than substituting for, this local store: a design synced from or committed to a repository is fetched or pushed only on explicit user action through a same-origin API proxy, with the OAuth token held in an HTTP-only cookie the client never reads directly. Because the working copy in IndexedDB is authoritative between explicit syncs, closing the browser or losing network connectivity does not put in-progress edits at risk, and multiple browser tabs open on the same document are reconciled through an ownership token so that only one tab is permitted to write at a time.

#### Interoperability and extensibility

Two additional subsystems extend the tool beyond native editing. First, an import/export layer translates between the native document format and the legacy cadnano2 JSON schema (including its lattice-parity conventions for scaffold/staple strand assignment) as well as export formats consumed by external simulation tools, notably oxDNA and mrDNA. Second, a plugin system allows researchers to run arbitrary Python analysis or transformation scripts against a design directly in the browser: plugin code executes inside a dedicated Web Worker running Pyodide (a WebAssembly build of CPython), so plugin execution never blocks the UI thread, and a plugin process cannot mutate application state directly. It can only return data (or, for a restricted "mutation log" plugin class, a validated sequence of typed model operations), which the main thread then applies through the same command/transaction machinery used by interactive editing. This keeps every code path that touches the design, whether initiated by a mouse click or by a Python script, subject to the identical undo-recorded, transactional mutation boundary. More details about the Plugin system are included in Supplementary Note 6.

**Supplementary Codebox S1.** Interfaces of the domain model.

```typescript
/** Serialization root. A document may hold several independently placed designs. */
interface FoldnanoDocument {
  id: string;
  name: string;
  parts: Part[];
}

/**
 * Sole owner of DNA topology and mutation. Delegates geometry to Plane/DesignRegion,
 * but is the only object permitted to create, connect, or remove strand data.
 */
interface Part {
  planes: Plane[];
  regions: DesignRegion[];
  virtualHelices: VirtualHelix[];
  oligos: Set<Oligo>;
  segmentsLookup: Map<string, OligoSegment>; // segmentId -> segment
}

/** A persisted 3D coordinate frame that one or more regions are placed on. */
interface Plane {
  id: string;
  name: string;
  origin: Vec3;
  u: Vec3;
  v: Vec3;
  normal: Vec3;
}

/** How a subset of virtual helices is laid out, edited, and constrained. */
interface DesignRegion {
  id: string;
  name: string;
  kind: 'HONEYCOMB' | 'SQUARE' | 'FREEFORM';
  planeId: string;
  vhOrder: string[]; // virtual helix ids, in region-local row order
}

/** One helical axis; owns two antiparallel strand directions. */
interface VirtualHelix {
  id: string;
  index: number;
  regionId: string;
  latticeCoords?: LatticeCoord; // set for HONEYCOMB / SQUARE regions
  localFrame?: Frame; // set for FREEFORM regions
  length: number;
  strandSets: [StrandSet, StrandSet];
}

/** One strand direction on a virtual helix; stores segment identity only. */
interface StrandSet {
  strandIndex: 0 | 1;
  segmentIds: Set<string>; // resolved via Part.segmentsLookup
}

/** A routed DNA strand, assembled from one or more connected segments. */
interface Oligo {
  id: string;
  color: string;
  segments: Set<OligoSegment>;
}

/** The atomic routed unit: a contiguous run of bases on one strand of one VH. */
interface OligoSegment {
  id: string;
  virtualHelixId: string;
  strandIndex: 0 | 1;
  fivePrime: SegmentEnd;
  threePrime: SegmentEnd;
  slots: Slot[]; // one per base position, holds sequence + skip/insert state
}

/** A segment terminus; a crossover is a 3' end connected to a 5' end. */
interface SegmentEnd {
  index: number; // base-pair index along the virtual helix
  connectedTo?: SegmentEnd; // present for crossovers, absent for a free end
}

interface Slot {
  bpIndex: number;
  sequence: string; // 'N' if unassigned
  skipOrInsertion?: number;
}

type Vec3 = [number, number, number];
type Frame = { origin: Vec3; basis: [Vec3, Vec3, Vec3] };
type LatticeCoord = { col: number; row: number };
```

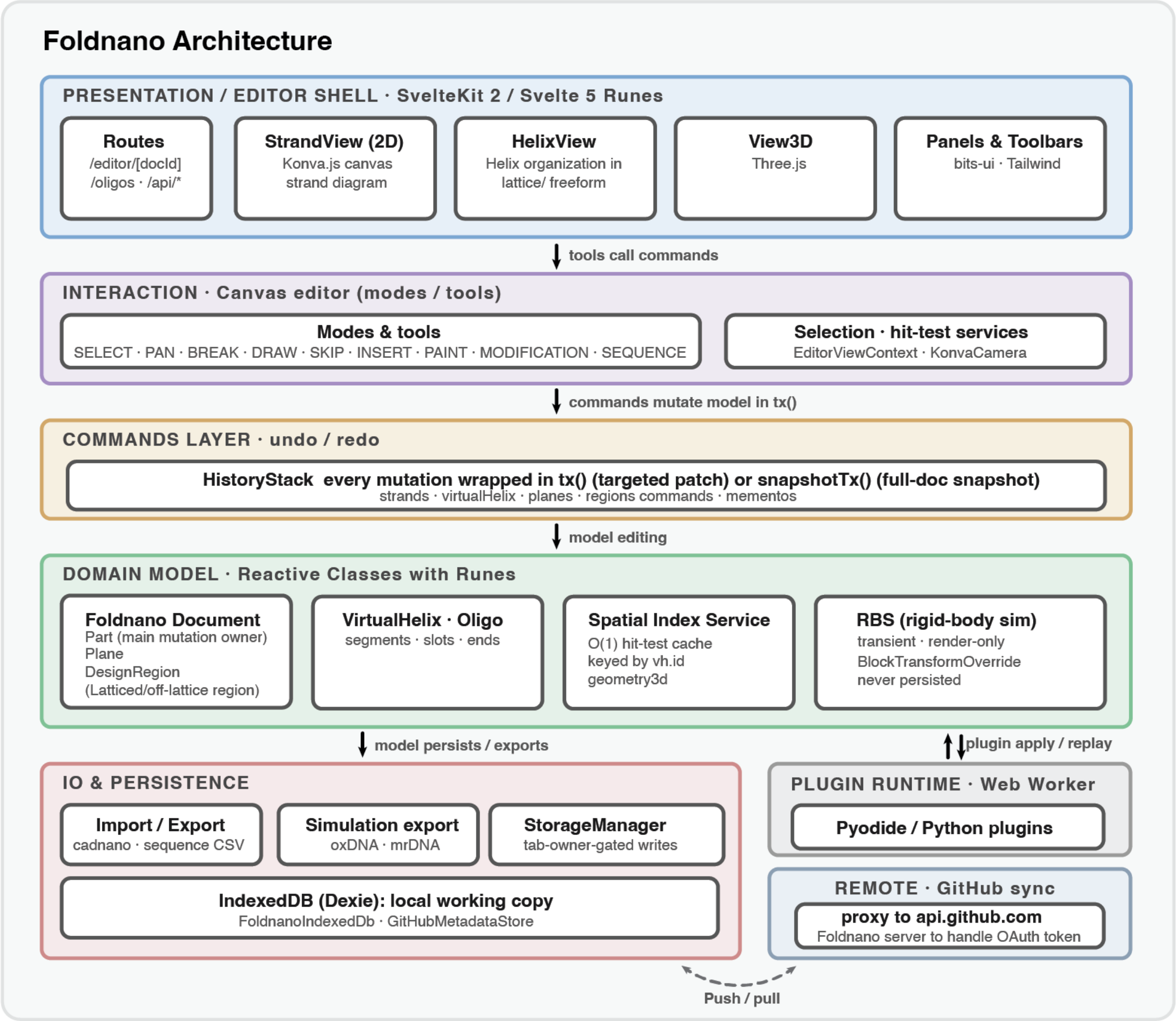



**Supplementary Figure S1.** Architecture diagram of the platform.

### Supplementary Note 2. Cadnano compatibility and sequence validation

#### Scope of Cadnano compatibility

Foldnano reads Cadnano JSON as a topology interchange format. The importer reconstructs virtual helices, strand intervals, strand direction, crossovers, loops or skips, and strand colours. Cadnano interchange is not the native Foldnano storage format and is **lossy**: sequences, chemical modifications, oligo names and Foldnano-specific region information are not preserved in Cadnano JSON files. Freeform regions cannot be completely represented in Cadnano (for example, in Cadnano JSON files virtual helix orientation will be missing), and Cadnano export is therefore limited to a compatible lattice region. Native Foldnano JSON is used for lossless application storage.

Below, we used 10 published Cadnano-based design files from Nanobase (https://nanobase.org/) to evaluate import/export and sequence generation.

#### Import-export round trip

For each of the ten published Cadnano designs, the original Cadnano JSON document (J0) was imported into Foldnano (P1), exported as J1, re-imported as P2, exported as J2 and re-imported as P3 (Supplementary Fig. S2). J0-J1 was the main comparison. We matched virtual helices by number, then compared helix position and length, scaffold and staple routing, strand direction, crossovers, loops, skips, and provided colours. Raw differences in spelling, values, vstrand order and colour-entry order were reported separately. The P1-P2 comparison additionally tested preservation of the Foldnano topology, whereas J1-J2 and P2–P3 tested whether further cycles introduced recurring changes.

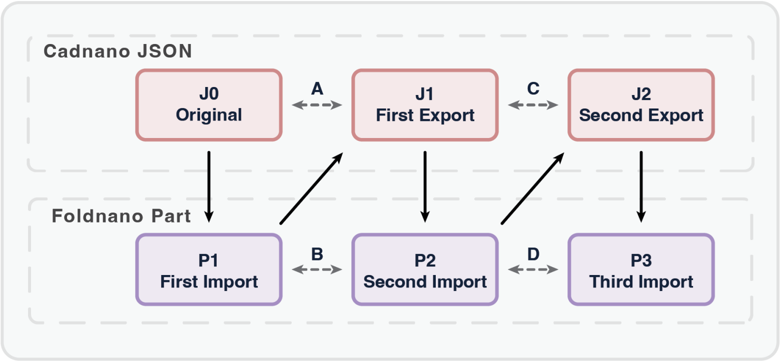


**Supplementary Figure S2.** Cadnano Import-export round-trip comparison workflow. A (J0-J1): Cadnano data preservation; B (P1-P2): Foldnano Part preservation C (J1-J2): JSON export stability; D (P2-P3): Foldnano Part stability

All ten designs completed the full pipeline. Virtual-helix geometry, strand and crossover topology, loops and source-provided colours were preserved in all ten designs. Eight designs agreed exactly for every in-scope property. In the other two, nine deletions were relocated: eight in `4FSF_25_2b_complete_full_loopbackscaffold.json` and one in righthanded_turbine_only.json. Code inspection confirmed that this was an explicit conversion: `relocateSkipsOffCrossovers()` moves deletions away from constrained crossover positions and emits an import warning. We therefore report these as warned inconsistencies rather than unexpected failures. No unexpected in-scope differences were found. P1 and P2 agreed for all ten designs, and no further changes occurred in J1-J2 or P2-P3.

The remaining differences did not alter topology. The exporter numerically reordered `vstrands` in four designs and reordered some `stap_colors` entries in all ten, while preserving the position-to-colour mapping. In Hilbert, 118 self-referential scaffold predecessor records were written in the regular neighbouring-predecessor form. This representation is explicitly accepted by the importer, and the P1–P2 comparison confirmed equivalent topology. Missing scaffold colours were generated during import and written during export, producing 222 additional `scaf_colors` entries. The export also used `scaf_loop`/`stap_loop` instead of the original `scafLoop/stapLoop` spelling and included empty segments and warnings helper fields. Manual J0/J1/J2 comparisons corroborated these findings. Toolbar-based manual export additionally removed whitespace from the top-level design name in four files. This was traced to toolbar-specific name sanitisation rather than the cadnano converter and did not affect topology. Per-design results are reported in Supplementary Table 2.

**Supplementary Table S1.** Summary of Cadnano import/export preservation and round-trip stability

| Design | Refs | Original cadnano data preserved | Classified J0→J1 differences | Round-trip stability |
| --- | --- | --- | --- | --- |
| **Aggregate (10 designs)** | | **Geometry, routing, loops, and colours: 10/10; exact skips: 8/10** | **9 warned deletion relocations in 2 designs; 0 unexpected differences** | **P1–P2 preserved: 10/10; no further J1–J2 or P2–P3 changes: 10/10** |
| Krishnan pin pore | 1 | yes | 24 staple-colour order changes; 1 scaffold colour added | yes |
| 4FSF loopback scaffold | 2 | except exact skip positions | 40 staple-colour order changes; 96 scaffold colours added; 8 warned deletion relocations | yes |
| 8hb | 3 | yes | 4 staple-colour order changes; 11 scaffold colours added | yes |
| Force clamp | 4 | yes | 21 staple-colour order changes; 1 scaffold colour added | yes |
| Hilbert | 5 | yes | 106 VH positions reordered; 118 equivalent scaffold-tuple rewrites; 27 staple-colour order changes; 1 scaffold colour added | yes |
| Large Tetrascaffold | 6 | yes | 28 staple-colour order changes; 1 scaffold colour added | yes |
| NRs antenna | 7 | yes | 53 staple-colour order changes; 108 scaffold colours added | yes |
| N nanobase | 8 | yes | 16 VH positions reordered; 29 staple-colour order changes; 1 scaffold colour added | yes |
| Right-handed turbine | 9 | except exact skip positions | 38 VH positions reordered; 22 staple-colour order changes; 1 scaffold colour added; 1 warned deletion relocation | yes |
| Slotted cross | 10 | yes | 30 VH positions reordered; 31 staple-colour order changes; 1 scaffold colour added | yes |

#### Sequence-output comparison

After import, the test scaffold sequence `scaf8634`, consisting of 8634 nucleotides, was assigned to the scaffold route in Foldnano. This sequence was selected because it is the longest scaffold built into the application and covered every scaffold route in each of the ten published cadnano designs. Foldnano then generated complementary sequences for the non-scaffold oligos from the reconstructed topology. Independently, the same source design and scaffold sequence were processed with `cadnano 2.5.2.1`, and reference oligo sequences were exported using cadnano's `Oligo.sequenceExport()` method. The compared set comprised every linear oligo except the unique longest oligo, which was identified as the scaffold. The scaffold was not compared, because its sequence is scaf8634 as both cadnano’s and Foldnanos used it. Two designs have circular scaffold routes; these were linearised at the same crossover in both Foldnano and cadnano before the sequence was assigned.

Before comparison, representation differences that did not alter oligo identity were standardised. Row order was ignored because cadnano does not emit oligos in a stable order. The "?" marker used by cadnano for an unsequenced position was treated as equivalent to the "N" used by Foldnano. Foldnano's export included additional 5′- and 3′-modification columns. These columns were excluded because chemical modifications were not part of the oligo-identity criterion; all entries were empty, confirming that no modification data were discarded. Colour was also excluded because it carries no sequence information and is assigned differently by the two implementations. Of the 1898 compared oligos, 1888 had identical colours. The remaining ten had no colour recorded at their 5′ endpoint in the source file, causing Foldnano to generate a colour while cadnano supplied its own default. Sequence orientation was not standardised: both implementations reported sequences 5′→3′, and these were compared directly.

To verify the oligo identity, this required an exact match on the 5’ endpoint, the 3’ endpoint, the length and the complete sequence. This matching was done on a one-to-one basis and evaluated in both directions. Each oligo was reduced to a single string combining its 5′ endpoint, 3′ endpoint, length and sequence, and the two outputs were compared by matching these strings. A matched reference string was removed from the pool so that it could not match a second time, and any string left unmatched on either side was reported.

Across the ten published designs, Foldnano and cadnano agreed exactly for all 1,898 compared oligos, comprising 69,767 nucleotide positions. No disagreement was found in any base, any oligo length, or any route endpoint, and no oligo appeared in one output but not the other. Of the positions compared, 3,993 (5.7%) were unsequenced in both implementations because no scaffold base lies opposite them; this fraction varies between designs from 0.0% to 37.2%. Supplementary Table 3 summarises the per-design results. We also manually verified the automated comparison. For each of the ten published designs, the scaffold sequence was applied, and the oligo sequences were exported through the Foldnano interface; these exports matched the cadnano reference exactly for all 1,898 oligos.

As a representative example of the imported topology, Supplementary Fig. S3 shows the source and imported topology for `8hb_2ab_8f`.

**Supplementary Table S2.** Sequence comparison between Foldnano and Cadnano 2.5 across ten published designs.

| Design | Ref | Scaffold route length (nt) | Oligos compared cadnano / Foldnano | Exact matches | Non-exact matches | Compared oligo nucleotides | Unsequenced nucleotides | Verdict |
| --- | --- | --- | --- | --- | --- | --- | --- | --- |
| Krishnan pin pore | 1 | 7249 | 191/191 | 191 | 0 | 7810 | 794 (10.2%) | exact |
| 4FSF loopback scaffold | 2 | 7247 (circular) | 208/208 | 208 | 0 | 6908 | 0 (0.0%) | exact |
| 8HB | 3 | 769 | 32/32 | 32 | 0 | 1225 | 456 (37.2%) | exact |
| Force clamp | 4 | 7686 | 229/229 | 229 | 0 | 8206 | 520 (6.3%) | exact |
| Hilbert | 5 | 7968 | 184/184 | 184 | 0 | 7392 | 0 (0.0%) | exact |
| Large Tetrascaffold | 6 | 6940 | 223/223 | 223 | 0 | 7182 | 242 (3.4%) | exact |
| NRs antenna | 7 | 7249 (circular) | 249/249 | 249 | 0 | 8113 | 864 (10.6%) | exact |
| N nanobase | 8 | 7560 | 209/209 | 209 | 0 | 8258 | 756 (9.2%) | exact |
| Right-handed turbine | 9 | 7560 | 187/187 | 187 | 0 | 7887 | 335 (4.2%) | exact |
| Slotted cross | 10 | 8634 | 186/186 | 186 | 0 | 6786 | 26 (0.4%) | exact |
| **Aggregate** | | **769–8634** | **1898/1898** | **1898** | **0** | **69767** | **3993 (5.7%)** | **10/10 exact** |

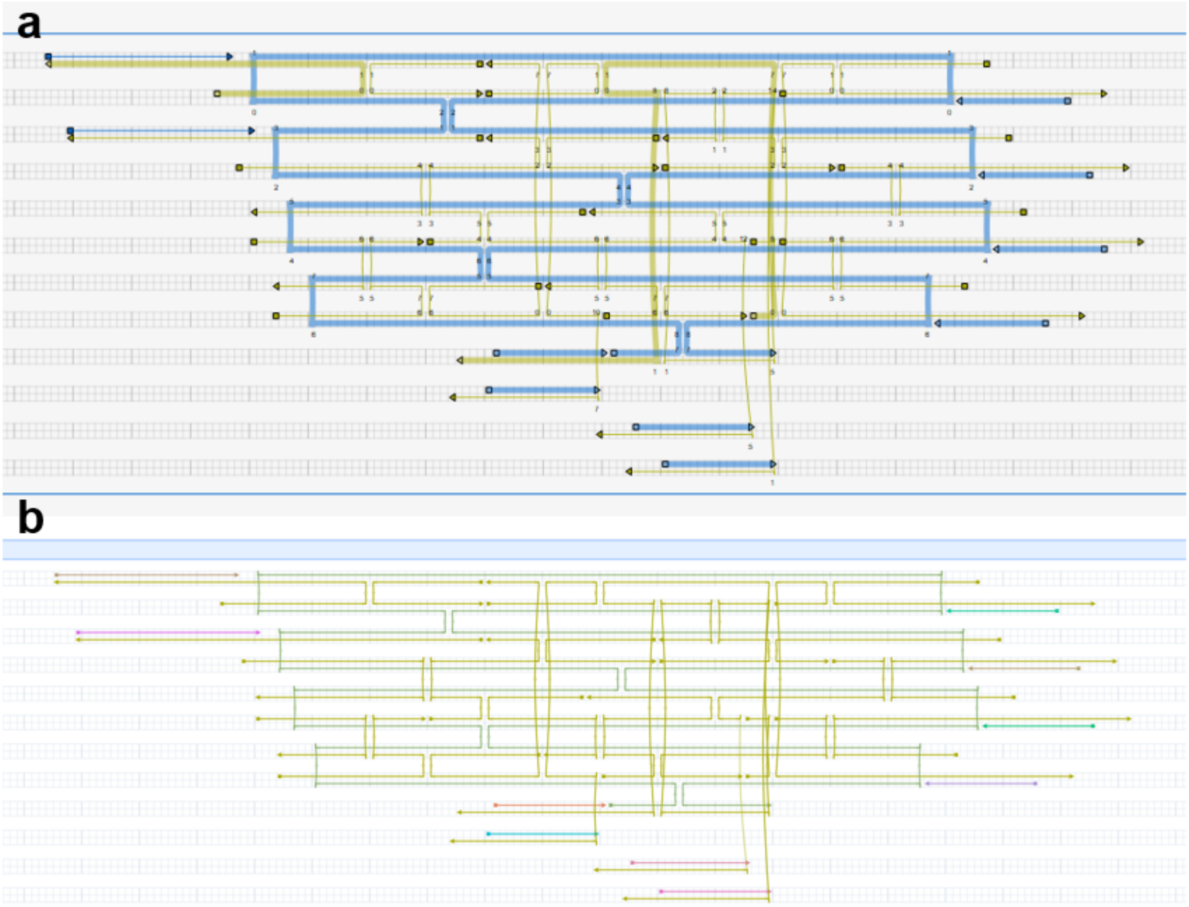


**Supplementary Figure S3.** Source and imported topology for 8hb_2ab_8f. (a) The published design in the Cadnano 2.5.2.1 path view. (b) The same file after import into Foldnano, in the strand view.

### Supplementary Note 3. 3D structure rendering and export

#### The 3D line model

Foldnano's default 3D view renders each virtual helix as two backbone polylines (one per strand direction) plus crossover connectors. Backbone points are placed at a fixed radius from the helix axis, at a fixed axial rise per base pair.

The angular position of a backbone point is

$$\theta(bp) = strandIdx \times 180° + twistOffset + twistPerBase \times bp$$

where `strandIdx` is 0 or 1 for the two antiparallel strands of a helix. Because the two strands differ by exactly a 180° term at the same bp, complementary backbone points are placed diametrically opposite one another on the same cross-sectional circle: this is a deliberate simplification, not an omission, since it avoids encoding the major/minor groove asymmetry in the coarse line model, and keeps the same simplified geometry used downstream (see below).

The line model does account for insertions and deletions, but only as a simplified axial correction rather than physically resolved extra structure. When the view's "insert/skip physical effects" toggle is on (the default), `buildPhysicalOffsetMaps` accumulates, per virtual helix and strand, a running axial offset equal to (slot sequence length − 1) summed over preceding base positions, so a run of insertions stretches the polyline and a run of deletions compresses it. This shifts where later backbone points fall along the helix axis, but it does not add or remove individual backbone vertices for the inserted bases themselves; a fully nucleotide-resolved rendering of an insertion is only available through the nucleotide-resolution mode described next.

#### Nucleotide-resolution rendering and export

Nucleotide-level detail (the 3D view's "***Show NT Model***" toggle, rigid-body simulation, and oxDNA export) is built from one shared, format-agnostic model, `buildSimulationNtModel`, so all three consumers place every nucleotide identically. This model expands each base pair into one or more physical layers (one for a normal base, zero for a symmetric deletion, 1 + n for a symmetric n-base insertion), splits each helix into spans between constrained crossover anchors, and computes each nucleotide's centre-of-mass position and backbone-to-base (a1) and backbone-direction (a3) orientation vectors in nanometres. `helixGeometry.ts` consumes this model directly for the NT view; `oxdnaExport.ts` divides every position by

OXDNA_NM = 0.8518 [11] to convert nanometres to oxDNA simulation units and writes the classic `.dat`/`.top` pair.

Complementary nucleotide centre-of-mass positions in the exported structure are placed exactly 180° apart around the helix axis, with no groove asymmetry encoded in the position itself. This is intentional, not a limitation. The major/minor groove in oxDNA2 is not a property of the starting centre-of-mass positions; it comes from a tangential offset applied to the interaction sites $backbone\ site = r - 0.4\ a_1 + 0.3408\ a_2$ [11], which the force field uses to relax any starting configuration toward groove-correct B-DNA geometry during simulation. Foldnano's export therefore deliberately does not apply a groove offset to the written coordinates. The groove that is visible when the exported file is opened in oxView is a rendering artefact of that same tangential offset formula applied by the viewer for display purposes only (shifting the apparent backbone-to-backbone angle from 180° to roughly 140°).

#### Rigid-body preview

A flat cadnano-style lattice layout is convenient for editing but not physical: crossovers that represent folding edges can leave connected regions of a design far apart in 3D. Foldnano offers a fast, topology-first relaxation preview toward a folded layout rather than a full molecular-dynamics simulation, which would be too slow for interactive use and can fail outright from a lattice starting point.

The approach is inspired by oxView's cluster rigid-body simulation[12], but the implementation differs: block extraction is driven by Foldnano's own model topology and constrained-crossover semantics rather than oxView's clustering based approach. The design is partitioned into rigid blocks by union-find over `OligoSegment` spans, merging spans that belong to one continuous segment, that are complementary occupied spans on the same virtual helix (duplex material as one rigid body), or that are joined by a geometrically constrained crossover (`SegmentEnd.isConstrained` flag). Unconstrained crossovers are left as flexible Hookean springs between blocks rather than welded. For collision handling, each block's occupied helix ranges collapse into simplified capsules rather than per-nucleotide checks, keeping the pass tractable at design scale.

One rigid body per block is then integrated for a fixed number of steps with spring, torque, and capsule-repulsion terms, using solver defaults chosen to be close to oxView's. The solver runs in a Web Worker for a live preview (progress streamed roughly every 50 steps), falling back to chunked main-thread simulation if the worker doesn't respond within 1.5 s.

The result is strictly a rendering-time overlay: a position/rotation transform per block that the 3D view and exporters may apply, but which is never written into `vh.localFrame`, `vh.latticeCoords`, or the saved document. Because a rigid block cannot bend internally, the solver always runs on ideal, insert/skip-free geometry; length changes from insertions or deletions are layered on afterwards in rendering and export only. A secondary, solver-independent diagnostic colours each crossover by its spring-length-to-rest-length ratio, giving a quick visual read of strain in the relaxed layout.

### Supplementary Note 4. Plugin-system architecture and development

#### Plugin execution model

Foldnano executes Python plugins through Pyodide in a web worker (**Supplementary Figure** S4). A plugin receives a serialized representation of the current design rather than a direct reference to the live application model. Depending on its declared contract, it returns an analysis artefact, a replacement design, or a mutation log. The host validates and previews the result before applying an accepted structural change through Foldnano’s command history. This design keeps model mutation and undo/redo ownership in the host application.

Plugin parameter forms and side panels are rendered by Foldnano from declarations supplied by the plugin. Plugin authors therefore need not implement a separate application interface. The plugin development guide, contract definitions and examples are available at https://foldnano.xinshilab.com/docs

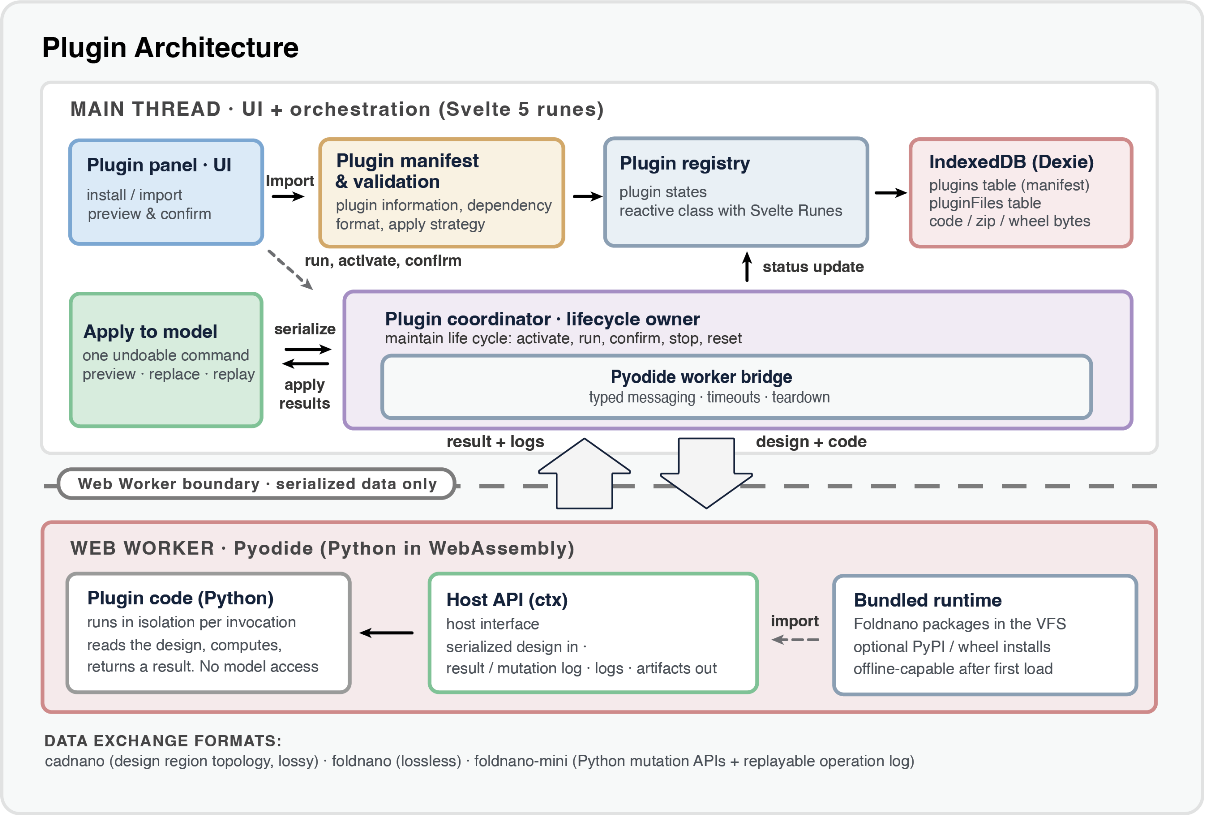


**Supplementary Figure S4.** Architecture diagram of the plugin system.

#### Plugin package structure

Foldnano's plugin system is designed so that an existing command-line DNA-origami tool can, in the common case, be adapted with a small, mechanical wrapper rather than a rewrite. A plugin is a directory (packaged as a zip) containing the tool's Python source plus one additional entry-point file, `plugin.py`, together with a JSON manifest inside the zip (**Supplementary Figure** S5). At runtime, the tool executes inside a Web Worker running Pyodide, so its numerical logic runs as ordinary CPython, unmodified by the browser environment; only the boundary between the Python tool and its caller needs to change.

That boundary has three parts, all mediated by a single object, `PluginContext` (`ctx`), that the worker constructs and passes to the plugin's `run(ctx)` function:

1. **Input**. Instead of reading a file from disk, the plugin reads the current design from ctx: `ctx.get_part_as_cadnano_json()` for tools written against the cadnano2 data model, or `ctx.get_part_as_foldnano_json()` for tools written against Foldnano's native model. `ctx.get_param(name, default)` exposes user-facing options as plain values, with the option set and its widgets (dropdown, number field, checkbox) declared once in the *manifest* rather than parsed from arguments.
2. **Output.** Instead of writing files to disk, the plugin calls `ctx.set_result_cadnano_json(...)` (or the foldnano-JSON equivalent) to hand back a modified design, `ctx.write_artifact(name, data)` for any side output such as a report table or a plot, and `ctx.set_result()` for a small structured summary shown in the plugin output panel.
3. **Packaging.** The manifest (an `*.fplugin.json file`) declares the plugin's format (which of the two input/output representations above it uses), its `applyStrategy` (how the returned design is merged back into the host document: replace the whole part, replace only the active region, and so on), the URL of its zipped source if it is loaded remotely, its pure-Python package requirements, and the parameter list consumed by `ctx.get_param`.

Everything else, the tool's own algorithms, data structures, and internal file layout, is left untouched. This is a deliberate design point: a plugin author is expected to change only how the tool receives its input and returns its output, not how it computes.

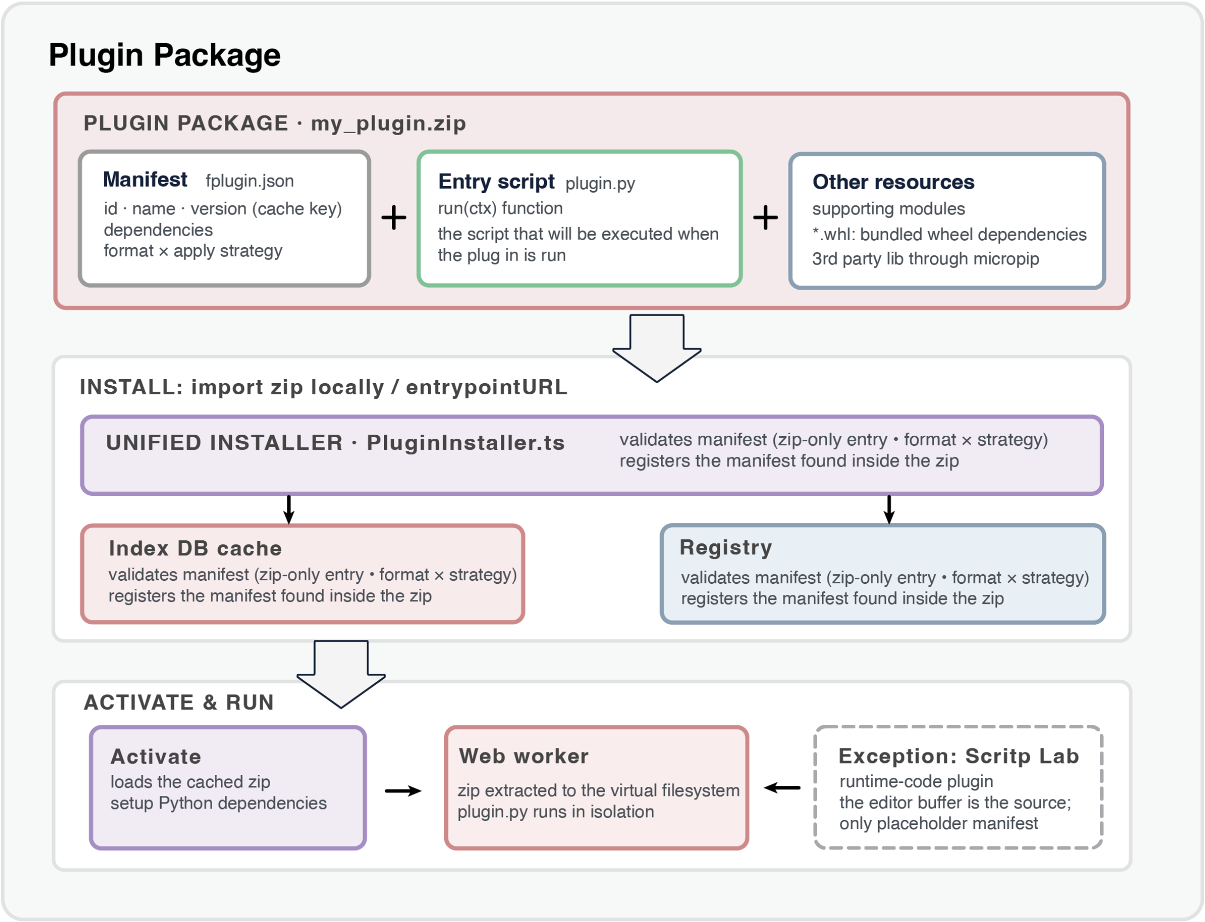



**Supplementary Figure S5.** Architecture diagram of a typical plugin package and typical execution workflow.

#### Converting an existing Python tool into a plugin

#### pyOrigamiBreak as an example

pyOrigamiBreak is an existing command-line tool [13] that optimises staple break positions in a cadnano design by thermodynamic scoring. Converting it followed the three-part boundary above, and the resulting diff against the original CLI source is concentrated almost entirely in I/O rather than in the optimisation code itself.

**Core algorithm: unchanged**. The break-search and scoring classes in `autobreak.py` and `origamidesign.py`, and the staple-row generation call path (`oligo.end_to_end_edge.get_csv_row_object()`), are structurally preserved. Three supporting modules (`utilities.py`, `validate.py`, `scaffolds.py`, covering melting-temperature/free-energy calculation and scaffold sequence lookup) are copied byte-for-byte. The main control flow of the plugin entry point mirrors the original CLI `run()` step for step: parse parameters, seed the random generator, build the design object, configure break rules and scoring, load the design, run scoring or optimisation, and export results, just against the in-memory `ctx` object instead of the filesystem.

**I/O layer: replaced.** The changes needed for the browser environment are: reading the design from `json_dict` via `cadnano.fileio.v2decode.decode()` in memory rather than `Document.readFile()` from disk; writing results as in-memory CSV and PNG buffers rather than an Excel workbook, an SVG heatmap, and a zipped output directory; and forcing matplotlib's non-interactive Agg backend, since there is no display surface inside a worker. A short progress-printing dependency (`fastprogress`) is replaced with plain `print()`, since it is presentation-only and does not affect the optimisation loop's order or results.

**The entry point.** plugin.py is the only genuinely new file. It reads the eight user-facing parameters (scaffold sequence, break rules, scoring function, min/max staple length, solution count, random seed, read-only flag) off ctx, builds the same `DefaultArgs` object the CLI would have built from argparse, calls the tool's own (lightly adapted) `run_plugin(cadnano_json, args, ctx)`, and then routes that function's return value back through `ctx`: the modified design through `set_result_cadnano_json`, the staple table and score plot through write_artifact, and a short numeric summary through `set_result`. The manifest (`pyOrigamiBreak.fplugin.json`) declares format: "cadnano_json" and applyStrategy: "replaceRegion", so the host applies the returned design to the currently active region under one undo step, and lists `cadnano2_5_mini`, `numpy`, `pandas`, and `matplotlib` as the pure-Python wheels the worker must load before running it.

A handful of behaviours were intentionally narrowed rather than ported: the plugin exposes only the CLI option subset above (custom score aggregation, sorted-oligo processing, and permutation search are not exposed in the UI), and it accepts a literal sequence string rather than a filesystem path for custom scaffolds, since the worker is not able to access users’ file system.

The plugin version of pyOrigamiBreak is a fork of the original repository under MIT license, and the code and all modification history can be found at https://github.com/xinshi-kul/pyOrigamiBreak_mini

#### Cadnano 2.5 plugin: cadnano_mini

We additionally packaged Cadnano 2.5 as a special plugin named “cadnano_mini”, so that other cadnano-type plugins (the plugins that use the Cadnano JSON as data exchange format) can directly import this mini version in their script and directly utilise its functions to edit designs. The packaging process is the same as shown above. The only special point about Cadnano_mini is that it cannot be used as a standalone plugin; therefore, it does not appear in the current *Plugin Hub*. Other plugin developers can declare their dependence in the plugin manifest as `cadnano2_5_mini`, as exemplified in the pyOrigamiBreak plugin (which also uses cadnano_mini as a dependence)

The plugin version of Cadnano2.5 is a fork of the original repository under the BSD-3 license, and the code and all modification history can be found at https://github.com/xinshi-kul/pyOrigamiBreak_mini

#### Plugin ‘standard’ and ‘custom’ environment and concurrency

There are two Python runtimes possible for the plugins. The `requirements` field of a plugin manifest decides which of the two the plugin uses. Plugins whose requirements are all unversioned Pyodide-distribution names (e.g. `numpy, pandas`) or standard extras (first-party pinned wheels referenced by bare name, currently `cadnano2_5_mini`) run in the shared standard environment, a persistent runtime where standard plugins activate side by side with no reinstall on switch. Anything else (off-distribution package names, any version specifier, or any `.whl`) routes the plugin to a dedicated ‘custom environment’, of which only one can be active at a time: activating a custom plugin evicts the previous one (with confirmation to the user if it is busy).

Within the standard environment, the plugin's own code runs in a fresh namespace each run but installed libraries and their state are shared with other standard plugins. The ‘standard environment’ is preferred because it avoids unnecessary version pins and reinstallation during, and the plugin developers should ship wheels only for libraries missing from the Pyodide distribution.

More information about plugin development can be found at:
https://foldnano.xinshilab.com/docs/

### Supplementary Note 5. Other noticeable features shipped at first release

#### Circular scaffold binding map

Foldnano includes a circular scaffold map for inspecting how staples bind along a designated scaffold. After an oligo is marked as the scaffold, the map represents the scaffold as a circular or near-circular coordinate system and projects each staple onto that scaffold route. Staple-bound scaffold intervals are shown as arcs, while staple crossovers and staple segments that bridge scaffold crossovers are shown as chords. This representation gives a compact view of staple coverage, crossover distribution and long-range routing relationships that are difficult to see in the linear strand editor alone.

The map is also designed as a quality-control view rather than only a schematic. It distinguishes circular, nicked circular and linear scaffold routes; shows radial bars for double-stranded segment lengths; and includes histograms for segment length and crossover span. Users can zoom, hover to emphasize individual staples, select staples back in the strand view, export the map as SVG and copy histogram data for downstream analysis.

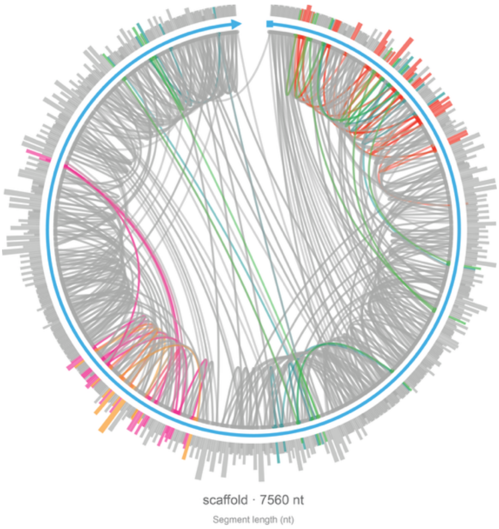


**Supplementary Figure S6.** Example of a circular scaffold map (with an artificial start and end cut) exported directly from Foldnano.

#### 3D Overlay of PDB files

Foldnano’s 3D view can load protein structures from PDB files as non-editable reference overlays in the same scene as the DNA design. The current implementation parses Cα traces from ATOM records, separates chains and chain segments, and renders each chain as a coloured backbone trace. This makes it possible to visually inspect how a DNA nanostructure is positioned relative to a protein or protein complex without converting the protein into the editable DNA model.

PDB overlays can be translated or rotated with the 3D gizmo, hidden, ghosted, framed by the camera, duplicated and removed. Importantly, Foldnano remembers the placement of PDB overlays in the native Foldnano design file, while leaving the PDB geometry itself external; when the same PDB source is reloaded, saved placements can be restored. The feature is intentionally lightweight at first release: it is a Cα-trace overlay, not an all-atom molecular viewer or mmCIF parser at this moment. This makes it most appropriate for design-context checks, steric intuition and figure preparation rather than detailed molecular analysis.

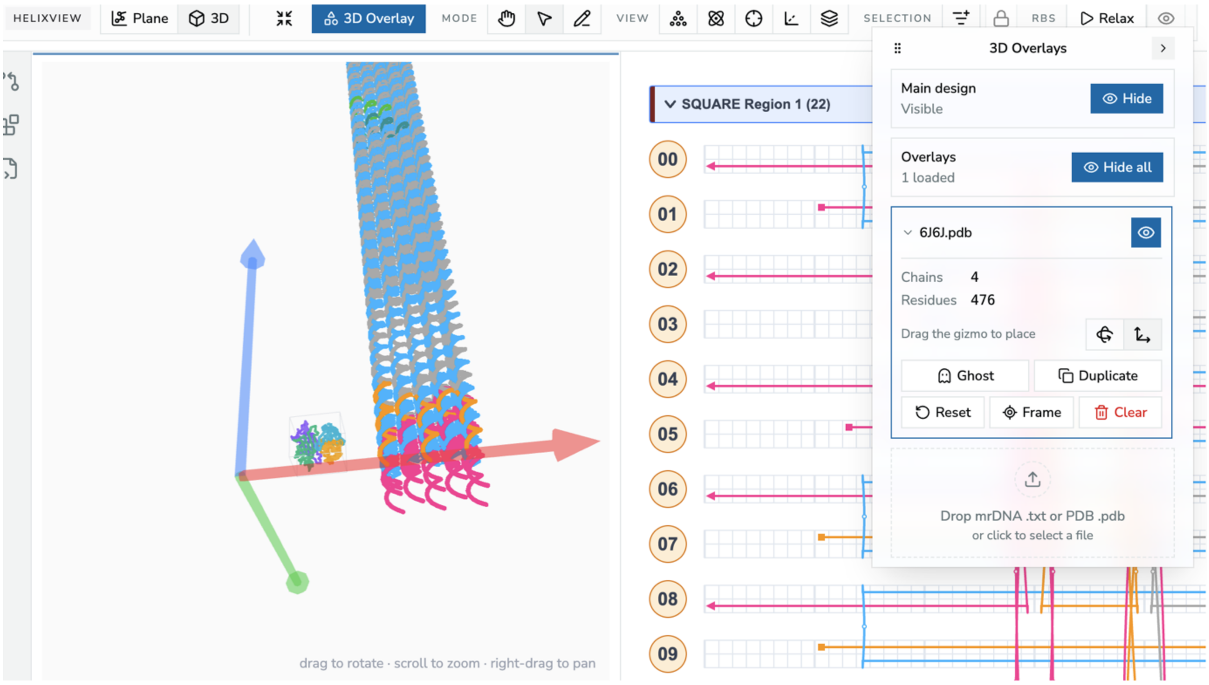


**Supplementary Figure S6.** Example of a PDB overlay (Streptavidin 6J6J) next to a DNA origami bundle, all to scale.

#### Opening externally hosted Cadnano and Foldnano files

Foldnano can open externally hosted Cadnano and Foldnano JSON design files directly through a link to the editor. The source file URL is supplied as a query parameter (/editor?url=<encoded-file-URL>), allowing a shared link to launch the design in the interactive workspace for inspection, editing and three-dimensional visualisation without first downloading and manually importing the file. The same format parsers used for local file import process the retrieved design. This feature supports files served over HTTP or HTTPS, provided that the host permits cross-origin access (CORS).

This linking mechanism could be integrated into design repositories such as NanoBase through an “Open in Foldnano” link beside a compatible design file, connecting published structures to an interactive design environment. Such integration requires a publicly accessible file URL and appropriate cross-origin permissions on the hosting server. Designs opened this way initially remain in memory; users can explicitly save a local working copy in the browser or export a file after inspection or modification.

#### Documentation and testing for human contributors and coding agents

Foldnano provides documentation for human developers and AI coding agents, covering the platform’s architecture, DNA model, editing and history mechanisms, plugin system and coding conventions. AI coding agents were used during development of the platform, and this experience informed contributor documentation that makes architectural constraints and development practices explicit. Repository-level instructions direct agents to relevant technical guides and specify requirements for model mutations, undoable operations, data persistence and verification. The documentation site also provides LLM-readable text exports, including an index (/llms.txt), combined documentation (/llms-full.txt) and separate exports of the user, plugin-development and contributor guides. These exports use the same Markdown sources as the human-readable site, providing consistent guidance for plugin authors and platform contributors.

An extensive automated test suite complements this documentation, covering core model behaviour, editing operations and undo/redo, sequence handling, file interchange, simulation exports, plugin integration and persistence. Unit, regression and round-trip tests provide executable checks of expected behaviour, helping human contributors and coding agents identify unintended changes during development. Together, the documentation and tests support contributions that follow the project’s architecture and coding conventions as the platform evolves.
